# Herbivore load and leaf damage in *Datura stramonium* have distinct genomic associations and contrasting links to reproduction

**DOI:** 10.64898/2026.12.19.775493

**Authors:** Ivan M. De-la-Cruz, Juan Núñez-Farfán

## Abstract

The plant traits that deter insects from settling or laying eggs can differ from those that limit feeding. Here, we asked whether herbivore abundance and leaf damage map to different regions of the plant genome and how each relates to reproductive success. We mapped quantitative trait loci in 162 plants from a single *Datura stramonium* F₂ family exposed to natural herbivory in Teotihuacán, Mexico, combining repeated counts of three beetle species and measurements of leaf damage with data on leaf chemistry, growth, survival, and seed production. Two loci exceeded trait-specific genome-wide significance thresholds, one on chromosome 8 for leaf damage 15 days after transplanting and the other on chromosome 11 for a composite measure of herbivore load at day 45. The strongest herbivore associations varied among species, life stages, and census dates, and their overlap with genomic associations for plant traits was consistent with chance. Only seven of 42 trait–region profiles were approximately additive, and alleles from the high-alkaloid parent were associated with both greater and lesser leaf damage across regions. After accounting for plant height, reproductive success was higher in plants with greater herbivore load at day 45 and lower in plants with greater leaf damage at day 60. Overall, our study provides insights of how tracking herbivore abundance and tissue loss separately through the growing season can reveal genetic associations and links to reproduction that a single measure of herbivory would miss.

## Introduction

Insect herbivores can drive rapid evolutionary change in plant populations (Agrawal et al. 2012). However, the fitness benefits of plant defenses depend on which herbivores they affect and when herbivory occurs during plant development (Boege and Marquis 2005). Chemical defenses, such as tropane alkaloids, and physical defenses, such as trichomes, can influence both herbivore establishment and subsequent tissue consumption (War et al. 2018). For example, defenses that deter host selection or oviposition can reduce herbivore abundance, whereas others may limit feeding by herbivores already established on the plant (Agrawal et al. 2012; War et al. 2018). Consequently, plants hosting similar numbers of herbivores may sustain substantially different levels of damage, and the fitness consequences of such damage may vary depending on when it occurs during plant development (Boege and Marquis 2005). Understanding the evolution of plant resistance therefore requires determining whether herbivore abundance and tissue loss share a genetic basis and how variation in each relates to plant survival and reproduction under natural herbivory (Núñez-Farfán et al. 2007; Anderson and Mitchell-Olds 2011).

Quantitative trait locus (QTL) mapping links phenotypic variation to inherited genomic regions, allowing comparisons of the location, direction, and magnitude of genetic effects (Young 1996). This approach has been used, for example, to characterize the genetic basis of variation in defensive compounds in eucalypts and resistance to multiple herbivores in willow (Rönnberg-Wästljung et al. 2006; Freeman et al. 2008). In *Arabidopsis thaliana*, some QTLs for trichome density and chemical defenses overlapped with those for resistance to *Pieris brassicae* larvae, although the specific traits underlying resistance remained largely unresolved (Pfalz et al. 2007). In soybean, QTLs associated with Japanese beetle incidence, measured as the percentage of plants hosting beetles, differed from those associated with defoliation severity (Yesudas et al. 2010). Together, these studies suggest that different components of plant resistance may have distinct genetic backgrounds. Moreover, the genetic architecture of resistance may also vary throughout plant development. Ontogenetic changes in leaf chemistry and tissue quality can influence which herbivores feed on plants and how much tissue they consume (Boege and Marquis 2005; Barton and Boege 2017). For example, in *A. thaliana*, resistance QTLs differed between seasonal field cohorts (Weinig et al. 2003), and genomic associations with glucosinolate profiles differed between seedlings and mature leaves (Chan et al. 2011). Thus, averaging foliar damage or herbivore abundance across a growing season, a common practice in ecological studies, can obscure genetic associations restricted to particular developmental stages or mask genetic effects that change direction over time. Thus, repeated measurements of plant traits, herbivore abundance, and foliar damage throughout plant development, while distinguishing among herbivore species, are needed to determine whether these traits share a genetic basis and whether the direction and magnitude of allelic effects remain consistent over time.

The annual herb *Datura stramonium* (Solanaceae) provides an opportunity to examine these questions because it hosts both specialist and generalist herbivores that differ in the timing of attack and the tissues they consume. Adults of the flea beetle *Epitrix parvula* feed on young plants, whereas larvae of the leaf beetle *Lema daturaphila* can consume much of the foliage of older plants (Núñez-Farfán and Dirzo 1994). The tissues consumed may also vary among life stages of the same herbivore species. For instance, adults of the weevil *Trichobaris soror* feed on leaves, whereas larvae consume developing seeds (Miranda-Pérez et al. 2016; De-la-Cruz et al. 2020b). Natural populations of *D. stramonium* in central Mexico also exhibit substantial variation in herbivore community composition, leaf trichome density, and concentrations of the tropane alkaloids atropine and scopolamine (Castillo et al. 2013, 2014, 2025; De-la-Cruz et al. 2020a, b). To examine the relationship between chemical defenses and resistance, we previously crossed two *D. stramonium* plants that differed 58-fold in total tropane alkaloid concentration. In their F₂ progeny, associations between individual leaf metabolites and herbivore abundance varied among herbivore species and life stages, and higher total metabolite concentrations did not consistently predict greater resistance (De-la-Cruz et al. 2020b). Furthermore, the association between resistance and seed production differed between years with contrasting abundances of *L. daturaphila* larvae (De-la-Cruz and Núñez-Farfán 2023).

Subsequent QTL mapping in the same F₂ family identified a locus on chromosome 3 associated with resistance averaged across four censuses during the growing season at two sites. At this locus, the allele inherited from the high-alkaloid parent was dominant (De-la-Cruz et al. 2024). However, whether this genomic region contributes to resistance against different herbivores throughout plant development and whether the high-alkaloid parent consistently contributes resistance alleles at other loci remain unknown. Parental differences in defensive traits do not necessarily predict the direction of allelic effects at individual loci, because both parents can contribute alleles that increase resistance, as demonstrated for induced aphid resistance in maize (Tzin et al. 2015). Thus, comparing the phenotypic means of the three genotypic classes in this F₂ family can reveal which parent contributes resistance alleles at individual loci and the extent to which their effects depart from additivity.

Here, we used repeated censuses of this *Datura stramonium* F₂ family under natural herbivory at one field site, where the main insect herbivore specialists of this species occur, to address three questions. First, are there genomic regions associated with damage/resistance to different herbivore species and insect life stages, and are the directions of allelic effects consistent among herbivores and throughout plant development? We further examined whether these regions coincide with those associated with alkaloid concentrations, plant growth, and reproduction. Second, do alleles inherited from the high-alkaloid parent consistently confer greater resistance, and to what extent are their effects additive? Third, how do herbivore abundance and foliar damage at different stages of the growing season relate to reproductive success?

## Methods

### Experimental design

We established the F₂ family by crossing two *D. stramonium* plants selected for contrasting total tropane alkaloid concentrations. The pollen donor came from Ticumán (TIC, Morelos, Mexico) and the pollen recipient from Teotihuacán (TEO, State of Mexico, Mexico) (De-la-Cruz et al. 2020a, b). In previous field studies, mean realized resistance (1 − proportion of leaf area consumed) was higher for plants from Ticumán (0.89 ± 0.004) than for plants from Teotihuacán (0.63 ± 0.029) (Valverde et al. 2001, 2003; Fornoni et al. 2003; Castillo et al. 2013). Further details on the complete experimental design are provided in De-la-Cruz et al. (2020b) and De-la-Cruz and Núñez-Farfán (2023).

We quantified 21 tropane alkaloids in 45 candidate parents from Teotihuacán and 47 from Ticumán. The analytical methods are described in detail in De-la-Cruz et al. (2020a). For each plant, we summed the concentrations of all detected alkaloids. We selected the two plants that differed most in total concentration, Teotihuacán 1 and Ticumán 23. These plants exhibited a 58-fold difference in total alkaloid concentration, with 1,013 ng/g leaf in Teotihuacán 1 and 59,000 ng/g leaf in Ticumán 23.

We germinated seeds from three fruits of this cross and grew the resulting F₁ plants as described by De-la-Cruz et al. (2020a, b). We randomly selected one of the eight F₁ plants, bagged its flowers in the greenhouse to prevent pollen contamination, and allowed it to self-pollinate. Therefore, all F₂ plants belonged to a single family. Seeds from the parental plants and the F_1_ and F_2_ progenies were scarified to promote germination, immersed in water, and maintained in an environmental chamber under a cycle of 12 h of light and 12 h of darkness, with temperatures of 30 °C during the day and 25 °C at night and a constant relative humidity of 85%. Germinated F_2_ seedlings were subsequently transplanted into 237-mL plastic pots containing a 1:1 mixture of sand and vermiculite and randomly distributed across greenhouse benches. Each F₂ plant received 500 mL of water daily until transfer to the field, as reported in De-la-Cruz et al. (2024).

### Field experiment

#### Experiment

We germinated a random sample of F₂ seeds as described above. In 2018, when the first two true leaves emerged, we transplanted 230 F₂ seedlings into an experimental plot at Teotihuacán and exposed them to natural herbivory (De-la-Cruz et al. 2020b). Seedlings were arranged in a completely randomized design and spaced 1 m apart in a regular grid. We regularly weeded the plot to minimize interference and competition from other plant species. We refer to the five field censuses as S1–S5, corresponding to 15, 30, 45, 60, and 75 days after transplanting, respectively. Census dates index time in the field and do not specify a developmental stage for each plant.

#### Damage by herbivores

We quantified the percentage of leaf area consumed by chewing herbivores at all five censuses using BioLeaf (Machado et al. 2016; De-la-Cruz et al. 2020b). At each census, we photographed eight randomly selected, fully expanded leaves per plant with a mobile phone (Samsung Galaxy S6 Edge). BioLeaf estimates the percentage of leaf area removed from each leaf (Machado et al. 2016). We assigned 100% damage to completely defoliated plants (De-la-Cruz et al. 2020b). Complete defoliation did not necessarily indicate death because living plants could produce new leaves. We recorded survival at S5 and assigned a damage score of 100% to the 56 plants classified as dead. The scored values for dead plants were included in the mapping dataset.

#### Herbivore abundance

At S1–S3, the same observer counted adults of *Epitrix parvula*, *Lema daturaphila*, and *Trichobaris soror* on each plant, along with *L. daturaphila* larvae and egg clusters on leaves. Egg clusters recorded oviposition, whereas adult and larval counts recorded the number of insects present. We counted only adults of *E. parvula* because larvae and pupae develop in the soil. We counted *T. soror* adults on leaves at the field censuses and counted larvae inside fruits during seed counts. We analyzed these larval counts separately from the census data. <u>Plant performance.</u> At S5, we assessed survival and collected, bagged, and labeled each fruit individually. We counted seeds in the laboratory and used total seed production per plant as a proxy for maternal fitness (Motten and Antonovics 1992; Núñez-Farfán et al. 1996; Mauricio and Rausher 1997). We recorded initial plant height and measured height (cm) at S1–S4. Plant height was measured from the base of the stem at the soil surface to the tip of the terminal bud using a measuring tape.

#### Leaf chemistry

Chemical measurements for the F₂ plants were previously reported by De-la-Cruz et al. (2020b) and were used here as quantitative phenotypes for QTL mapping. Briefly, frozen leaf tissue was homogenized in 80% methanol containing 1% formic acid. Following centrifugation, extracts were analyzed by high-performance liquid chromatography coupled to time-of-flight mass spectrometry (HPLC–TOF–MS; Agilent 1260 Infinity/6230). Chromatographic peaks were individually integrated using MassHunter software (version B.06.00), with compound assignments based on mass spectra, retention times, and molecular formulae. The seven previously reported metabolites comprised four tropane alkaloids (atropine, scopolamine, 3-hydroxy-6-tigloyloxytropane, and anisodamine), phenylacetaldehyde, pyrroline, and an unidentified triterpenoid previously described as similar to azadirone (De-la-Cruz et al. 2020b). The original analytical protocol used an atropine calibration curve and expressed concentrations as μg atropine equivalents g⁻¹ of dry leaf mass. For mapping, we used the values recorded in the phenotype dataset (Supplementary Table S1) and summed the available values for the seven compounds to obtain total measured metabolite concentration. This measure differs from the total of 21 tropane alkaloids used to select the parents. Complete extraction procedures, instrumental settings, and compound identification details are provided in De-la-Cruz et al. (2020b).

#### DNA sequencing, SNP genotyping, and linkage mapping

We used the previously generated SNP genotype data and linkage map described by De-la-Cruz et al. (2024). Briefly, genomic DNA was extracted from fresh leaves of 163 F₂ plants grown in Teotihuacán using a modified CTAB protocol (Doyle 1991). Double-digest restriction-site-associated DNA sequencing (ddRAD-seq) libraries were prepared using EcoRI and Hin1II (NlaIII) restriction enzymes, with size selection of 400–600-bp fragments. We sequenced the libraries on an Illumina HiSeq X Ten. For both grandparents, we obtained 150-bp paired-end whole-genome reads on an Illumina HiSeq 4000. Reads were demultiplexed using bcl2fastq v2.19, quality-trimmed using Trimmomatic v0.32 (Bolger et al. 2014) with a Phred score threshold of >20, and aligned to the chromosome-scale *D. stramonium* reference genome using BWA v0.7.17 (Li and Durbin 2009). Read quality was inspected with FastQC (Andrews 2010) for both grandparents and a subset of F₂ plants. Alignments were sorted using SAMtools v1.10 (Li et al. 2009), and genotype posterior probabilities were estimated using SAMtools mpileup and scripts from the Lep-MAP3 pipeline. These probabilities, together with a pedigree specifying relationships among the grandparents, F₁, and F₂ generations, were used to construct the linkage map in Lep-MAP3 (Rastas 2017). We ran JoinSingles2All five times and OrderMarkers2 twice. Phased output from OrderMarkers2 was converted into genotype codes using map2genotypes.awk. Complete laboratory procedures and bioinformatic settings are provided in De-la-Cruz et al. (2024).

## Statistical analyses

### Phenotype definitions and derived variables

We grouped phenotypes into five categories for analysis and display (growth, chemistry, herbivore abundance, damage and resistance, and fitness). We standardized continuous phenotypes to a mean of zero and a standard deviation (SD) of one for joint visualization (Supplementary Figure S1). At each census, we defined realized resistance as one minus the mean proportion of leaf area consumed by chewing herbivores (Simms and Rausher 1987; Núñez-Farfán and Dirzo 1994). On the percentage scale, resistance equals 100 minus percentage damage. This measure integrates plant traits with exposure to herbivores and their feeding activity. We calculated two measures of growth. Height slope was the ordinary least-squares slope of height against the ordered measurement indices 0–4, including initial height and S1–S4. It describes the linear change in height per measurement interval, using all available observations when at least two were present. For mean height growth rate, we used only the two endpoints, initial height (alt0) and height at S4 (alt4). We retained the 45-day denominator used in the original field worksheet.

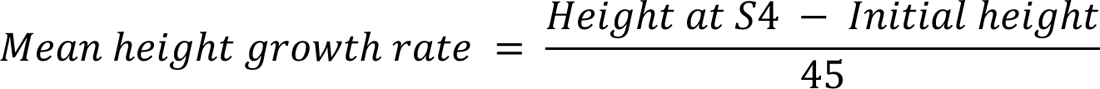

We expressed mean height growth rate in cm per day. To summarize herbivore load at each of S1–S3, we combined the counts of adults of *L. daturaphila*, *E. parvula*, and *T. soror* with those of *L. daturaphila* larvae and egg clusters. We transformed each count *C* as ln(1 + *C*), standardized it across plants within each census and component, and averaged the five standardized values with equal weights. We calculated the index only when all five counts were available. Positive values indicate above-average load for that census and negative values indicate below-average load. Because the index includes nonfeeding eggs, it cannot quantify tissue consumption.

We quantified cumulative foliar damage as the area under the curve (AUC) of percentage damage across the five equally spaced censuses. We averaged the percentages at the two ends of each interval and summed the four averages, giving a maximum of 400 percentage-point intervals. We calculated resistance AUC in the same way. The AUC and slope calculations used the S5 scores assigned to plants that died. For each plant, we also estimated the ordinary least-squares slope of percentage damage against census number (S1–S5), in percentage points per interval. Positive and negative slopes indicate increasing and decreasing percentages of damaged leaf area, respectively. Because we sampled leaves anew at each census, the percentage could decline as new leaves expanded or damaged leaves were lost.

### Variable transformations

We retained height, the two growth measures, and damage slope on their original scales. For damage and resistance percentages *x*, we calculated *p* = (*x* + 0.5)/101 and used ln[*p*/(1 − *p*)]. This adjustment gives finite values at 0% and 100%. For each AUC, we first divided by 400 and expressed the result as a percentage before applying the same adjustment. We used ln(1 + *x*) for each metabolite, their sum, individual herbivore counts, and seed production. Relative fitness (*w*) was seed production divided by 16.5 seeds, the rounded mean for the full field dataset (185 plants). We also scanned ln(1 + *w*) to reduce right skew while retaining plants with no seeds. We retained the original scale of *w* for the trait–region summaries so that relative fitness contributed only once.

### Marker quality control

We coded parental alleles as A for Teotihuacán (TEO) and B for Ticumán (TIC). The F₂ genotype classes were AA (TEO homozygote), AB (heterozygote), and BB (TIC homozygote). For each marker, genotype counts and the proportion of missing genotype calls were calculated, and deviations from the expected 1:2:1 Mendelian segregation ratio were assessed using chi-square goodness-of-fit tests. Monomorphic markers and markers with >20% missing genotype calls were excluded. Markers showing extreme segregation distortion (P < 10⁻⁸) were flagged, and intervals >20 cM between adjacent markers were recorded as linkage-map quality-control diagnostics. We retained 19,656 markers across 12 linkage groups.

### Genotype probabilities, kinship, and genome-wide QTL scans

Among 163 genotyped F₂ plants, 162 had matched phenotypic records. We retained quantitative phenotypes with at least 30 nonmissing observations and finite, nonzero variance. Data were imported into R/qtl2 v0.46 (Broman et al. 2019) as an F₂ cross. Genotype probabilities were calculated across the 12 linkage groups after inserting pseudomarkers at 1-cM intervals, assuming a genotyping-error probability of 0.002. To account for background genetic similarity while avoiding proximal contamination, we calculated leave-one-chromosome-out (LOCO) kinship matrices from genotype probabilities projected onto a 1-cM grid. Each matrix excluded the linkage group being scanned.

We scanned each quantitative phenotype with a linear mixed model using scan1 in R/qtl2, the corresponding LOCO kinship matrix, and no additional covariates. The logarithm of the odds (LOD) score is the base-10 logarithm of the likelihood ratio comparing a model with a QTL at a given position to a model without that QTL. For each phenotype, we used 1,000 permutations to estimate genome-wide thresholds from the maximum LOD score per scan. We classified peaks exceeding the α = 0.05 threshold as significant and those exceeding only the α = 0.20 threshold as suggestive. These thresholds account for the positions scanned within each phenotype. They do not adjust for the number of phenotypes. For significant and suggestive peaks, we defined support intervals by a 1.5-LOD decline from the peak and extended them to the nearest flanking markers.

### Estimation of QTL effects

At the highest LOD position for each quantitative phenotype, we estimated genotype-specific means with scan1coef and best linear unbiased predictions of genotype effects with scan1blup, retaining the LOCO kinship correction. We extracted genotype probabilities at each focal position and used fit1 to estimate effects and standard errors. Approximate 95% confidence intervals were calculated as the coefficient estimate ± two standard errors.

### Grouping the strongest genomic signals across traits

For each phenotype, we recorded the position with the highest LOD score across the genome (the top-LOD position), even when it fell below both thresholds. We ordered the 49 maxima (30 plant and 19 herbivore phenotypes) along each chromosome and grouped consecutive maxima ≤10 cM apart. Each group, including a single isolated maximum, is labeled a TOPREGION in the figures. For example, the three distinct positions in TOPREGION 23 were 84.1, 93.3, and 94.2 cM. Both gaps were under 10 cM even though the region spanned 10.1 cM. Region numbers identify groups of nearby maxima and do not rank their statistical support. A shared region denotes positional overlap and does not establish that the same locus affects both traits. For the clustering test, we counted each damage–resistance pair once (five censuses and one AUC) and retained only untransformed relative fitness, leaving 42 maxima. We randomized positions 10,000 times within their original chromosomes, sampling uniformly over each genetic map (NumPy PCG64, seed 260804). After regrouping positions at each iteration, we compared the largest number of traits in any region and the number of mixed plant–herbivore regions with their observed values. For each statistic, the upper-tail *P* value was the number of randomizations at least as extreme as observed, plus one, divided by 10,001.

### Regional genotype profiles

We defined a trait–region profile as the association of one phenotype with the genotype at a representative position in its region. Within each region, we used the position with the highest LOD score among its member traits. We assigned each plant its most probable genotype at that position if the posterior probability was at least 0.70. For traits with at least three observations and two genotype classes, we used one-way analysis of variance and Tukey-adjusted pairwise comparisons at α = 0.05. We assessed residual normality and homogeneity of variance with Shapiro–Wilk and Brown–Forsythe tests, respectively. These descriptive comparisons used assigned genotypes without kinship adjustment. They do not provide independent tests of QTL significance. We retained complementary resistance profiles for comparison with damage but counted each pair only once in summaries of inheritance and parental effects.

### Additive effects, dominance deviations, and inheritance modes

For each trait–region profile, we calculated the mean standardized phenotype for AA, AB, and BB plants. The A allele came from Teotihuacán and the B allele from Ticumán. The additive effect was *a* = (mean BB − mean AA)/2. The dominance deviation was *d* = mean AB − (mean AA + mean BB)/2. The full homozygote contrast was 2a. Positive additive effects indicated that the TIC-derived B allele increased the phenotype, whereas negative effects indicated that it decreased the phenotype. The dominance deviation quantified the departure of the heterozygote mean from the midpoint of the two homozygote means. We classified inheritance from these means. Profiles lacking an estimable mean for any genotype class were left unclassified. Profiles with an absolute difference between the BB and AA means of less than 0.10 phenotype standard deviations were classified as having a weak homozygote contrast. For the remaining profiles, we defined a tolerance equal to 25% of the absolute difference between the homozygote means. Approximately additive inheritance was assigned when the AB mean differed from the homozygote midpoint by no more than this tolerance. Overdominance and underdominance were assigned when the AB mean exceeded the higher homozygote mean or fell below the lower homozygote mean, respectively, by more than the tolerance. All remaining profiles were classified as TEO dominance or TIC dominance according to whether the AB mean was closer to the AA or BB mean. This final category included heterozygote means slightly outside the homozygote range that did not meet the threshold for overdominance or underdominance.

### Observed-scale phenotypic variance explained

For each trait–region profile, we calculated the percentage of phenotypic variance associated with the assigned genotype classes as PVE (%) = 100 × SS_between_ / SS_total_. SS_between_ was the sum, across genotype classes, of the squared difference between each genotype-specific mean and the overall mean, weighted by the number of individuals in that class. SS_total_ was the sum of squared deviations of individual phenotype values from the overall mean among the same analyzed individuals. Calculations included individuals with an assigned genotype class and a nonmissing phenotype, using the same phenotypic scale as the genotype-profile analysis. This descriptive PVE quantified the unadjusted association between genotype class and phenotype and was calculated separately from the kinship-adjusted QTL-effect estimates.

### Direction of parental allelic effects

We used the standardized difference between homozygote means (BB − AA) to ask whether TIC alleles consistently predicted greater defense. For comparison, we specified higher metabolite concentrations, lower herbivore counts or load, less damage, and higher fitness as the expected directions for TIC. These predictions provided us a common reference without assuming that every metabolite deters every herbivore. We assigned no direction to growth. We multiplied each contrast by +1 when the predicted direction was higher and by −1 when it was lower. Values above 0.10 SD supported the prediction, values below −0.10 SD opposed it, and intermediate values were classified as weak. We summarized these contrasts descriptively because measurements of the same process and profiles within a region are not independent.

### Temporal phenotypic associations of herbivory with fitness

We fitted separate Gaussian linear models to examine how foliar damage and herbivore load at each census related to reproductive success. For each plant with known survival and seed production, we calculated integrated reproductive success as *W* = *S* × *N*, where S indicates survival at day 75 (1 for alive and 0 for dead) and *N* is the observed seed count. We standardized ln(1 + *W*) across all plants with known outcomes. We standardized plant height, adjusted-logit foliar damage, and the composite herbivore load index separately at each census as *z* = (*x* − mean)/SD, where the mean and SD refer to that predictor at that census. We considered only predictors measured before the survival assessment. Damage was available at S1–S4 for these models and herbivore load at S1–S3. Each model included one herbivory measure and plant height at the same census. We report standardized slopes and nominal 95% confidence intervals and applied the Benjamini–Hochberg correction across the seven focal tests (Benjamini and Hochberg 1995).

## Results

### Phenotypic variation across plants and censuses

F₂ plants varied widely in growth, chemistry, herbivore abundance, leaf damage, and fitness (Supplementary Figure S1 and Table S1). Mean height increased 4.7-fold, from 11.0 cm at S1 to 51.7 cm at S4 (Supplementary Figure S1 and Table S1). Mean *L. daturaphila* abundance peaked at S2 for both adults and larvae, whereas mean *E. parvula* abundance was highest at S3 (Supplementary Figure S1 and Table S1). Median damage scores increased from 0.2% at S1 to 99.5% at S4 and declined to 41.0% at S5, when dead plants were scored as 100% (Supplementary Figure S1 and Table S1). Of 161 plants with known survival, 105 (65.2%) survived to day 75. Of 162 plants with seed counts, 61 (37.7%) produced no seeds. Relative fitness ranged from 0 to 21.6 (Supplementary Figure S1 and Table S1).

### Early leaf damage and herbivore load at day 45 map to different chromosomes

Two distinct QTLs exceeded the trait-specific genome-wide thresholds (Figure 1). The strongest signal for leaf damage at day 15 was on chromosome 8 at 93.3 cM (TOPREGION 23, LOD = 3.96), and that for herbivore load at day 45 was on chromosome 11 at 56.0 cM (TOPREGION 6, LOD = 4.06) (Figure 1 and Supplementary Figure S2). The complementary resistance measure yielded the same peak as damage at day 15 (Figure 1 and Supplementary Figure S2). Across all traits, the maxima formed 23 regions on 11 of the 12 chromosomes (Figure 1 and Supplementary Figure S2). Nine contained only herbivore traits, nine only plant traits, and five contained both (Figure 1 and Supplementary Figure S2). The mixed regions linked herbivore counts or load to chemistry (TOPREGIONs 3 and 20), height (TOPREGION 8), or damage (TOPREGIONs 5 and 23) (Figure 1 and Supplementary Figure S2). None included a fitness trait. In four mixed regions, only a plant trait crossed a permutation threshold (Figure 1). The peaks for 3-hydroxy-6-tigloyloxytropane, height at S2, and damage at S4 were suggestive, and the peak for damage at S1 was significant (Figure 1 and Supplementary Figure S2). All maxima in TOPREGION 20 were below threshold (Figure 1). Randomizing the 42 maxima within chromosomes provided no evidence of unusually large clusters (maximum of four traits, *P* = 0.842) or an excess of mixed regions (five, *P* = 0.303).

**Figure 1.**
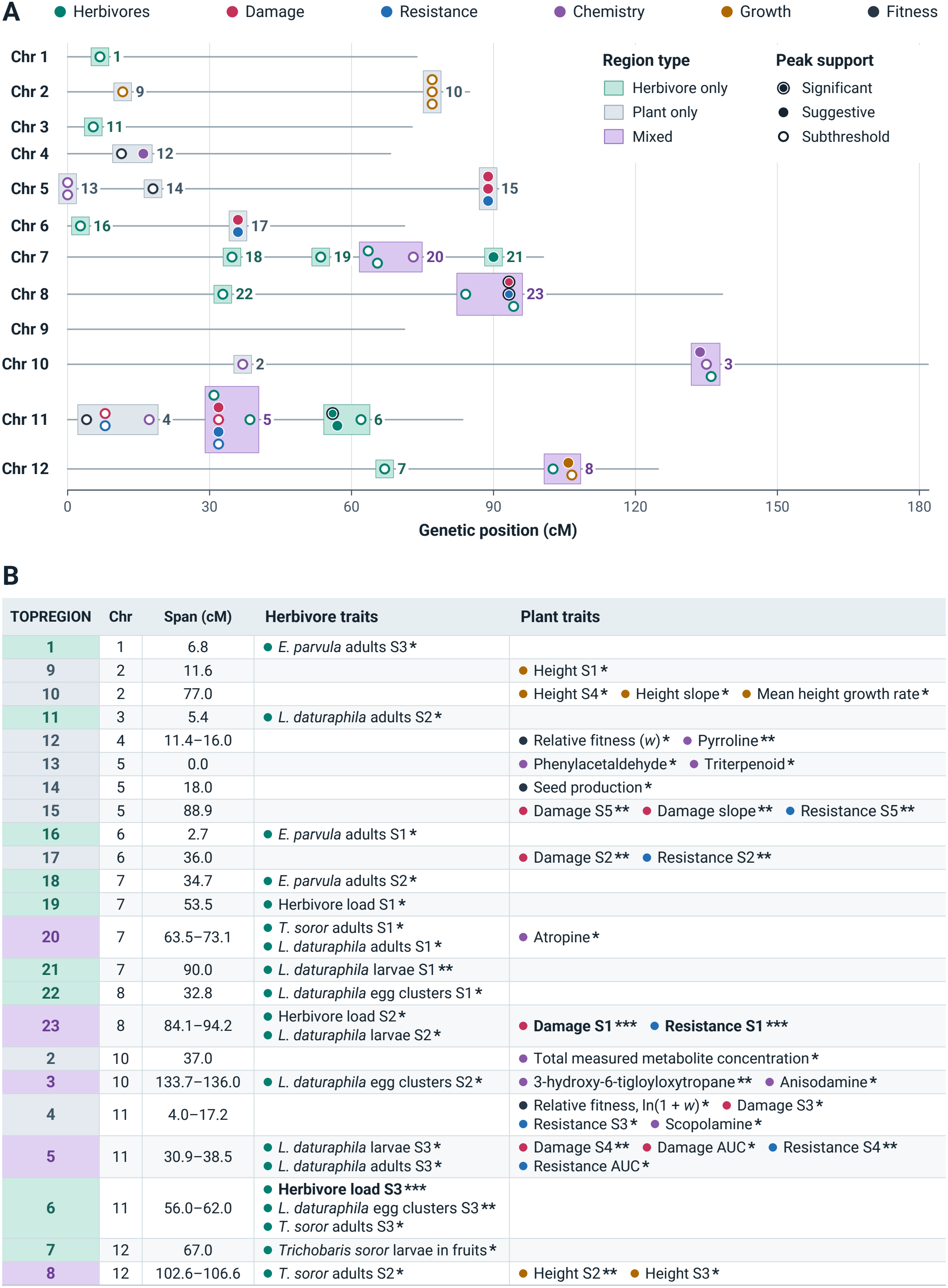
Genomic positions of trait maxima. **(A)** Circles mark the position of the highest logarithm of the odds (LOD) score for each of 49 phenotypes across 12 chromosomes. Color identifies trait class. Vertical offsets separate nearby maxima. Shading groups consecutive maxima ≤10 cM apart on the same chromosome into herbivore-only, plant-only, or mixed regions (TOPREGIONs). **(B)** Rows list the 23 numbered regions in map order, their spans in centimorgans (cM), and their constituent traits. Trait-specific permutation thresholds distinguish significant (black-rimmed circles, ***, α = 0.05), suggestive (solid circles, **, α = 0.20 only), and subthreshold maxima (open circles, *). S1–S5 correspond to 15, 30, 45, 60, and 75 days after transplanting. AUC denotes area under the curve.

### The strongest associations differed among censuses

No region containing a maximum for herbivore abundance or load at S1 also contained one at S2. At S3, five of the six herbivore maxima fell in TOPREGIONs 5 and 6 on chromosome 11 (Supplementary Figure S3). The maximum for *E. parvula* adults was on chromosome 1 (Supplementary Figure S3). The strongest damage signal occurred in a different region at each census, from TOPREGION 23 at S1 to TOPREGION 15 at S5 (Supplementary Figure S3).

### Herbivore abundance and leaf damage showed contrasting genotype patterns

Of the 14 regions with herbivore maxima, ten (71%) contained only one herbivore trait (Figure 2A and Supplementary Figure S4). Nine of these represented a single insect species and life stage, and one represented the composite load index (Figure 2A and Supplementary Figure S4). *Lema daturaphila* contributed the most maxima, spanning adults, larvae, and egg clusters (Figure 2A). The maxima for the three life stages fell in separate regions at S1 and S2 (Figure 2A). At S3, adults and larvae of *L. daturaphila* shared TOPREGION 5, whereas the egg-cluster maximum fell in TOPREGION 6 (Figure 2A and Supplementary Figure S4).

**Figure 2.**
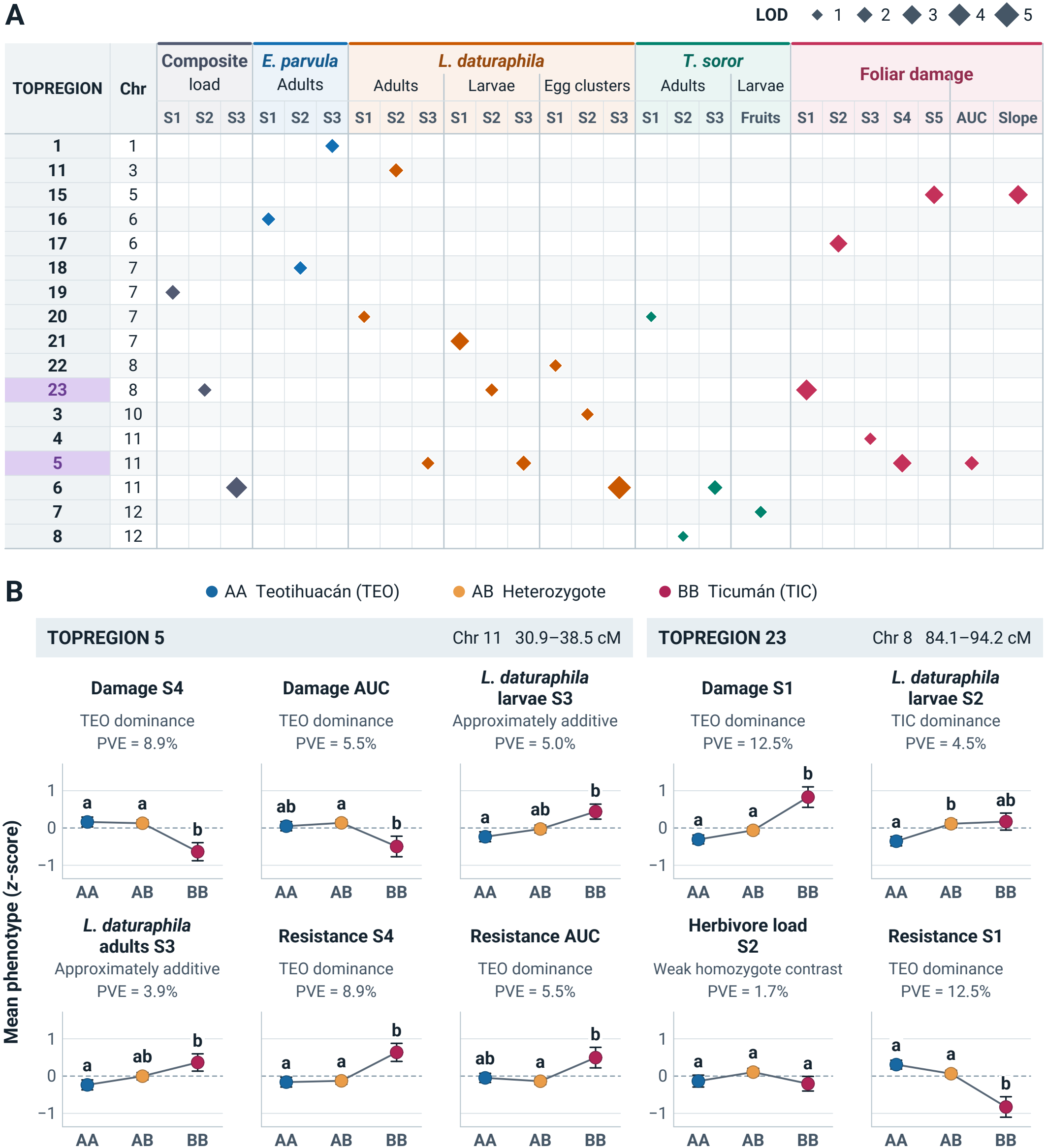
Herbivore abundance and leaf damage across censuses and genotypes. **(A)** Diamonds mark the region containing each trait’s maximum LOD score. Size indicates the score and color distinguishes insect taxa, composite load, and damage. Censuses S1–S5 occurred 15, 30, 45, 60, and 75 days after transplanting. “Fruits” denotes *Trichobaris soror* larvae counted in fruits. AUC denotes the area under the damage curve. Slope is the estimated change in foliar damage per census interval, in percentage points. **(B)** Points show standardized means ± SE for TOPREGIONs 5 and 23, highlighted in purple in A. Dashed lines mark the overall trait mean (*z* = 0). AA and BB denote Teotihuacán (TEO) and Ticumán (TIC) homozygotes, respectively, and AB denotes heterozygotes. Genotypes sharing a letter did not differ significantly in Tukey-adjusted comparisons (α = 0.05). Labels give the inheritance mode and percentage of phenotypic variance explained by genotype (PVE). Resistance is the complement of damage.

At TOPREGION 5 on chromosome 11, BB plants carried more *L. daturaphila* larvae and adults at day 45 than AA plants, yet showed less damage at day 60 (PVE = 8.9%) (Figure 2B). Mean cumulative damage was also lower in BB plants (PVE = 5.5%), although the BB–AA contrast was nearly significant (Tukey-adjusted *P* = 0.055) (Figure 2B). At TOPREGION 23 on chromosome 8, BB plants showed greater damage than AA plants at day 15 (PVE = 12.5%) (Figure 2B). At day 30, mean *L. daturaphila* larval counts were higher in both AB and BB plants than in AA plants, but only the AB–AA contrast was significant (Tukey-adjusted *P* = 0.029 for AB–AA and 0.101 for BB–AA, Figure 2B). In both regions, the herbivore maxima fell below the suggestive threshold (Figure 1A).

### Heterozygote means frequently departed from the homozygote midpoint

Only seven of 42 trait–region profiles (17%) were approximately additive (Figure 3A, B). In 16 profiles, the heterozygote mean resembled one homozygote mean more closely, with 12 classified as TEO dominance and four as TIC dominance (Figure 3A, B). In another 16, the heterozygote mean fell beyond the homozygote range (i.e., overdominance) by more than the specified tolerance, above it in 15 cases and below it in one (Figure 3A, B). Two profiles had weak homozygote contrasts. The remaining profile, damage at S2 in TOPREGION 17, lacked BB plants and could not be classified (Supplementary Figures S5 and S6).

**Figure 3.**
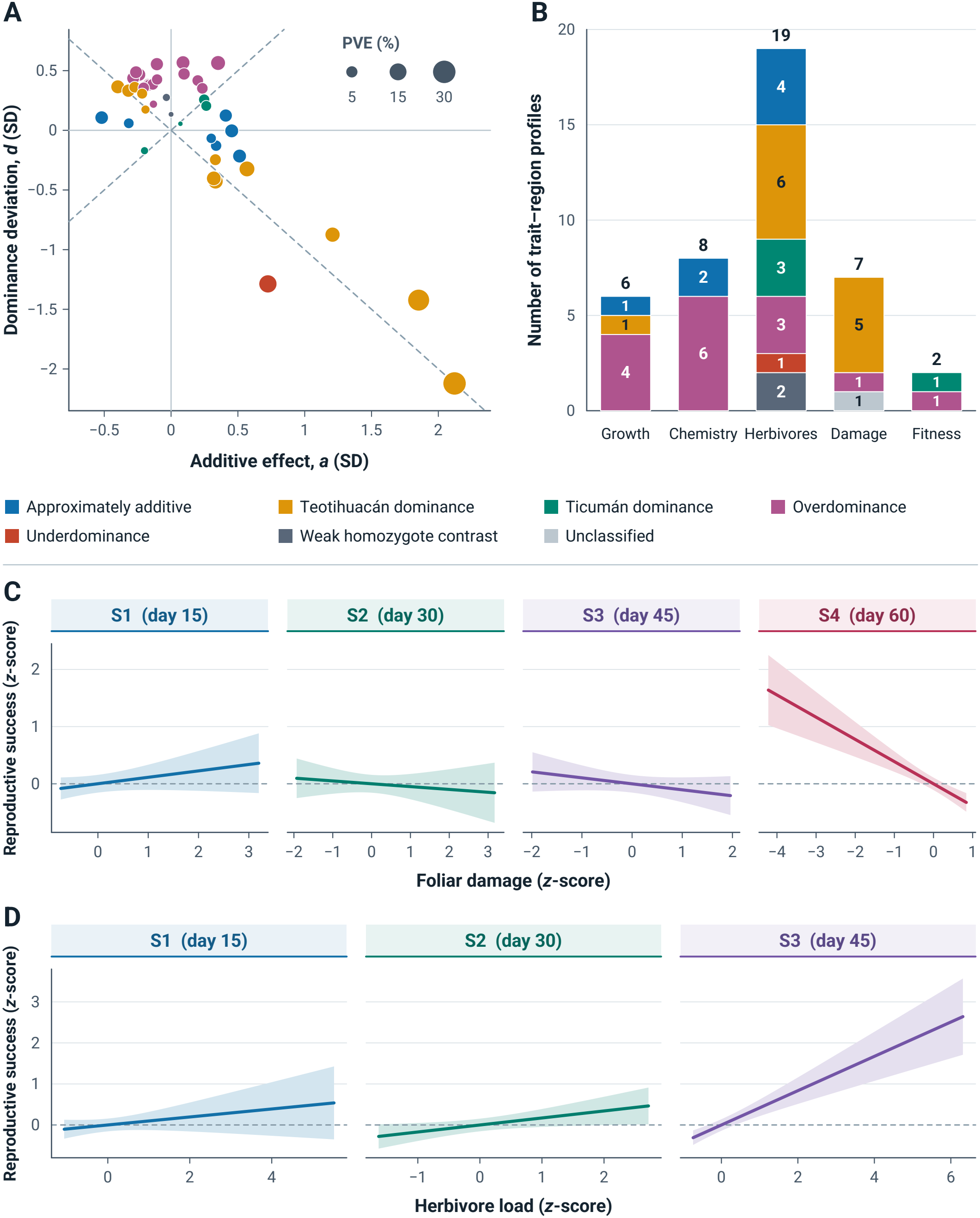
Inheritance of mapped traits and associations of herbivory with reproduction. **(A)** Circles show additive effects (*a*) and dominance deviations (*d*) in SD units for 41 estimable trait–region profiles. Circle size indicates the percentage of phenotypic variance explained by genotype (PVE). A positive additive effect indicates a higher mean for Ticumán than for Teotihuacán homozygotes. Dashed lines mark *d* = ±*a*. **(B)** Numbers within and above bars give counts by inheritance mode and trait class, respectively. Of 42 profiles, only damage at S2 in TOPREGION 17 lacked Ticumán homozygotes and remained unclassified. Colors indicate inheritance mode in A and B. **(C, D)** Fitted lines relate log-transformed, standardized reproductive success to foliar damage at S1–S4 (days 15, 30, 45, and 60) and herbivore load at S1–S3 (days 15, 30, and 45), respectively. Days are counted from transplanting. Predictors are standardized within censuses. Fits hold height at its census mean. Shading shows 95% confidence intervals for the fitted means. Horizontal dashed lines mark mean log-transformed reproductive success.

### Leaf damage and herbivore load show contrasting associations with reproductive success

After adjustment for plant height, reproductive success was lower in plants with greater damage at day 60, and higher in plants with greater herbivore load at day 45 (Figure 3C, D). These were the only two associations that remained significant after correction for seven tests (both adjusted *P* < 0.001, n = 161 per model, Figure 3C, D).

### Ticumán alleles did not consistently predict greater defense

Across 35 evaluable contrasts, 12 followed the predicted Ticumán direction, 21 opposed it, and two were weak (Supplementary Figure S5–S7). BB plants had higher values for four of eight chemical traits and lower values for the other fourt than the other genpotypes (Supplementary Figure S5–S7). Herbivore counts or load were higher in BB plants in 13 of 19 contrasts and lower in four (Supplementary Figure S5–S7). Across the four regions shared by multiple herbivore traits (TOPREGIONs 5, 6, 20, and 23), seven of nine contrasts showed higher means in BB plants (Supplementary Figure S5–S7). The two weak contrasts involved *T. soror* adults at S1 (TOPREGION 20) and herbivore load at S2 (TOPREGION 23) (Supplementary Figure S5–S7). The six estimable damage contrasts were evenly divided between greater and lower damage (Supplementary figure S7). BB plants had lower relative fitness at TOPREGION 12 but higher seed production at TOPREGION 14 (Supplementary Figure S5,S6). Both maxima fell below the suggestive threshold (Figure 1A,B). At the two regions with significant QTLs, BB plants had higher herbivore load at day 45 (TOPREGION 6) and greater damage at day 15 (TOPREGION 23) (Supplementary Figure S5,S6)). At TOPREGION 6, we assigned genotypes at the egg-cluster peak (57 cM), 1 cM from the herbivore load peak (Supplementary Figure S5). Only three BB plants were available for comparison with 18 AA and 76 AB plants (Supplementary Figures S5).

## Discussion

In this *Datura stramonium* F₂ family, the strongest genomic associations for herbivore abundance and foliar damage occurred on different chromosomes and at different times during plant development, suggesting that these components of resistance are at least partly under independent genetic control. Their phenotypic associations with reproductive success also differed: plants with higher herbivore load at day 45 had greater reproductive success, whereas plants sustaining greater foliar damage at day 60 had lower reproductive success. Thus, even within a single field site and growing season, herbivore abundance and foliar damage captured distinct components of plant–herbivore interactions, both in their genetic basis and in their associations with plant reproductive success.

Host finding, oviposition, larval establishment, feeding, and adult residence may each depend on different plant traits (Coley and Barone 1996; Anderson et al. 2013; Prager et al. 2014). For example, in the most harmful herbivore of *D. stramonium*, *L. daturaphila*, egg clusters reflect female oviposition, whereas subsequent foliar damage depends on larval establishment and feeding. The occurrence of the strongest genomic associations for egg, larval, and adult abundance of *L. daturaphila* in different regions during the first two censuses is consistent with partial genetic independence among plant responses to different herbivore life stages. However, genomic regions strongly associated with one herbivore trait may also exert weaker effects on others. Previous QTL studies have revealed varying degrees of overlap in the genetic basis of different components of resistance. In *Arabidopsis thaliana*, six QTLs were detected for resistance to *Pieris brassicae*, whereas only one weak QTL was detected for resistance to *Plutella xylostella* (Pfalz et al. 2007). In tomato (*Solanum lycopersicum*), one genomic region was associated with both Colorado potato beetle larval mass and leaf damage, another with damage alone, and none with larval survival (Vargas-Ortiz et al. 2018). In contrast, most QTLs for resistance to *Myzus persicae* in a peach interspecific cross overlapped with QTLs for aphid feeding behavior, consistent with a shared mechanism limiting phloem ingestion (Sauge et al. 2012). Collectively, these findings suggest that the extent to which different components of resistance share a genetic basis may depend on herbivore identity, herbivore life stage, feeding mode, and the underlying plant defense mechanisms.

The strongest genomic signals also shifted throughout the growing season. No herbivore-associated region identified in the first sampling session was shared with the second, and late-season signals became concentrated on chromosome 11. Likewise, the strongest genomic associations with foliar damage shifted among successive sampling sessions, potentially reflecting temporal changes in herbivore abundance and community composition. For example, early feeding by *E. parvula* exposes young plants to foliar damage, whereas a later increase in *L. daturaphila* larvae can result in extensive defoliation and even high mortality (De-la-Cruz and Núñez-Farfán 2023). As plants develop, changes in plant size, leaf quality, chemistry, and capacity to induce defenses may coincide with shifts in herbivore abundance and community composition (Boege and Marquis 2005; Barton and Boege 2017). Across *Datura* species, for example, leaf alkaloid concentrations vary between juvenile and reproductive stages (Kariñho-Betancourt et al. 2015). Moreover, it has been found that a resistance QTL for rabbit herbivory in *A. thaliana* differed between seasonal field cohorts (Weinig et al. 2003), most herbivory QTL in willow were specific to damage type and field location (Rönnberg-Wästljung et al. 2006), and developmental stage strongly alters the loci associated with glucosinolate profiles in *A. thaliana* (Chan et al. 2011). Even egg-mediated priming of resistance can occur during vegetative growth and disappear after flowering (Valsamakis et al. 2022). Indeed, earlier work with the same F_2_ progeny here studied showed that resistance was positively associated with seed production only in a year with a fivefold increase in *L. daturaphila* larvae and a 13-fold increase in damage (De-la-Cruz and Núñez-Farfán 2023). Thus, developmental changes in plant defenses, coupled with temporal variation in herbivore exposure, may help explain the observed shifts in genomic associations throughout the growing season in our study. However, because we transplanted all plants at the same time, later censuses sampled older plants under potentially different herbivore pressure. Thus, the census comparisons leave open how much of the shift in genomic associations reflects changes in the plants themselves and how much reflects changes in the herbivores they encountered.

The chromosomal regions identified in this study are distinct from the QTL previously mapped to chromosome 3 in the same F₂ family. That QTL explained 8.44% of the phenotypic variance in resistance averaged across four censuses at two field sites and showed dominance of the Ticumán-derived allele (De-la-Cruz et al. 2024). In the present study, we focused on one field site and used a different mixed-model approach to map foliar damage at individual censuses, cumulative damage, and its rate of change over the growing season. A locus associated with mean resistance across a growing season need not exhibit the strongest association at any individual census, particularly if averaging masks transient or opposing allelic effects. However, differences in site coverage, mapping methodology, and statistical power may also account for differences in the location of association peaks between studies. Thus, temporal summaries should complement repeated sampling sessions when the objective is to identify when genetic effects occur.

The two genomic regions shared by herbivore abundance and foliar damage reveal contrasting associations between parental alleles, herbivore abundance, and realized resistance. At TOPREGION 5, Ticumán homozygotes (BB) hosted more *L. daturaphila* adults and larvae at day 45 but exhibited less foliar damage at day 60 and lower cumulative damage than Teotihuacán homozygotes (AA). Greater herbivore abundance, therefore, did not necessarily translate into greater tissue loss, potentially reflecting differences in feeding intensity among genotypes. A similar pattern was reported by McArt and Thaler (2013) in *Oenothera biennis*, where genetically diverse plant assemblages hosted 28% more Japanese beetles (*Popillia japonica*) but experienced 24% less foliar consumption than genetically uniform assemblages. Likewise, QTL mapping in soybean identified distinct genomic regions associated with beetle incidence and defoliation, suggesting that these two components of plant–herbivore interactions can have different genetic bases (Yesudas et al. 2010). Alternatively, it is also possible that faster production of new leaves in BB plants could have reduced the proportion of damaged leaf area, even if herbivores consumed similar amounts of tissue across genotypes. This possibility aligns with the findings of Camargo et al. (2015), who demonstrated that populations of *D. stramonium* differ in their physiological and growth responses to defoliation. In contrast, at TOPREGION 23, BB plants experienced greater foliar damage at day 15 and hosted more *L. daturaphila* larvae at day 30 than AA plants. We hypothesize that plants experiencing greater early-season damage may have responded by producing new leaves, potentially favoring subsequent larval abundance. Such plant-mediated facilitation among herbivores has been documented in *Salix eriocarpa*, where herbivore-induced regrowth increased the availability of young leaves and promoted the subsequent abundance of leaf beetles (Nakamura et al. 2003). Overall, the contrasting associations observed across these genomic regions are particularly remarkably given that the Ticumán parent was characterized by higher alkaloid concentrations. Across natural populations of *D. stramonium*, Castillo et al. (2013) found that higher atropine concentrations were associated with greater foliar damage, indicating that higher investment in putative chemical defenses does not necessarily translate into greater resistance under natural conditions. Moreover, Rector et al. (2000) demonstrated that both resistant and susceptible soybean parents contributed alleles associated with resistance to *Helicoverpa zea* at different QTL. Similarly, our results suggest that the parental origin of alleles alone does not predict their association with resistance. Instead, realized resistance depends on the genomic region and potentially on the developmental context in which genetic effects are expressed. Together, these findings highlight the importance of distinguishing herbivore abundance from tissue loss when investigating the genetic architecture of plant resistance under natural conditions.

The inheritance patterns further illustrate why parental differences in metabolite concentrations do not necessarily predict which parent contributes alleles that increase resistance. Although the Ticumán-derived allele was dominant at the previously identified chromosome 3 QTL (De-la-Cruz et al. 2024), dominance of the Teotihuacán-derived (TEO) allele was more frequent across the trait–region combinations examined here. At TOPREGION 5, for example, heterozygotes resembled TEO homozygotes in foliar damage, whereas their mean counts of *L. daturaphila* adults and larvae were close to the midpoint of the two homozygote means. Thus, even within the same genomic region, inheritance patterns may differ among components of resistance. Recombination can also bring together complementary resistance alleles from both parents, potentially generating phenotypes beyond the parental range, as documented in maize and tomato (Tzin et al. 2015; Vargas-Ortiz et al. 2018). However, heterozygote means outside the range of the two regional homozygote means do not necessarily indicate transgressive segregation, which requires progeny phenotypes to extend beyond the parental phenotypic range (Rieseberg et al. 1999). Similarly, apparent overdominance at a genomic region may arise from true overdominance at a single locus, tightly linked loci in repulsion (pseudo-overdominance), or interactions among loci (Stuber et al. 1992; Kristensen et al. 2010). Thus, our results reveal nonadditive genotype–phenotype associations but do not establish their underlying genetic mechanisms or demonstrate a fitness advantage of heterozygotes.

The fitness analyses show why distinguishing herbivore abundance from damage is important. Plants with higher herbivore loads at day 45 had greater reproductive success even after accounting for height, whereas greater foliar damage at day 60 was associated with lower reproductive success. One explanation is that plants of similar height differed in how much foliage they supported or how far they had progressed toward reproduction. A plant with more leaf area could provide more sites for beetles to settle and lay eggs while also supporting greater seed production (Price 1991; Schlinkert et al. 2016). This possibility matters because the load index combined counts of adults, larvae, and egg clusters, and a high count can arise without extensive feeding. Indeed, at day 45 foliar damage showed no clear association with fitness. Thus, the positive association between herbivore load and fitness could arise because insects accumulated on plants that already had greater reproductive potential. However, by day 60, plants with more foliar damage had lower reproductive success. A large fraction of damaged leaf area late in the season could limit the photosynthetic tissue available to support seed filling, with little time remaining to replace lost foliage. An experiment in narrowleaf milkweed illustrates why the timing of tissue loss can matter. Rasmussen and Yang (2023) varied when monarch larvae fed and found that early feeding had its strongest effects on vegetative growth, whereas late feeding had its strongest effects on viable seed production. Thus, our results are consistent with a reproductive cost of having substantial damage late in the season. However, because the day-60 score could include tissue lost earlier, it identifies when damage was associated with reproductive success, while the timing of the feeding that produced it remains unresolved. The reproductive association with damage also has a precedent in the same F₂ family studied here. In Teotihuacán, greater resistance was associated with higher seed production only in 2018, when *L. daturaphila* larvae were about five times as abundant and foliar damage was about 13 times as high as in 2017 (De-la-Cruz and Núñez-Farfán 2023). In other words, the reproductive advantage associated with lower damage (i.e., resistance) varied between years and, our current analyses also suggest that this reproductive advantage of resistance can arise within a single growing season. Kerwin et al. (2015) addressed the corresponding genetic question in *A. thaliana* by growing lines that differed at specific glucosinolate genes across sites and years. The fitness of those lines depended on the environment. Collectively, all these results also provide information about that realized tissue loss was more informative about reproductive consequences than the number of herbivores present on plants. Our findings indicate that resistance cannot be inferred from herbivore abundance alone: the evolutionary consequence of an encounter depends on whether establishing herbivores actually remove tissue, the timing when damage occur, and whether the plant can maintain reproduction despite it through tolerance (Núñez-Farfán et al. 2007).

### Scope of the genomic and evolutionary inferences

When different loci affect different herbivores, life stages, or developmental periods, a changing herbivore community need not consistently favor the same alleles. Alleles beneficial in one context may be neutral or disadvantageous in another. If these differences translate into opposing fitness effects across contexts, they could contribute to the persistence of genetic variation in defense. This aligns with our previous evidence that selection on *D. stramonium* defenses varies among herbivores, populations, and years (De-la-Cruz et al. 2020b; De-la-Cruz and Núñez-Farfán 2023; Castillo et al. 2025). A direct comparison comes from *A. thaliana*, where the relative fitness of genotypes differing at glucosinolate genes changed among sites and years, with no genotype consistently performing best (Kerwin et al. 2015). Our results suggest a basis for such context dependence, although they do not demonstrate the maintenance of polymorphism. They also caution against expecting a single marker to predict broad resistance in breeding programs without validation across developmental stages, herbivore communities, and environments.

The strength of inference must nevertheless follow the statistical evidence. Genome-wide significant signals for late herbivore pressure at TOPREGION 6 and early damage at TOPREGION 23 provide the clearest QTL evidence. Suggestive peaks are targets for replication, whereas the remaining top-LOD positions describe the strongest associations for their respective phenotypes. Patterns of specificity or overlap involving these maxima should therefore be treated as hypotheses about genetic architecture. Co-localization likewise does not establish pleiotropy: within the broad intervals resolved by an F_2_ population, shared signals could reflect one pleiotropic gene, tightly linked genes, or limited mapping resolution. The cross represents only two parental genomes, and the F_2_ design provides limited recombination. Larger advanced-intercross or recombinant populations would help separate linked loci and refine TOPREGION 6, TOPREGION 23, and reproducible suggestive regions. Replication across years and reciprocal field sites would test whether temporal turnover is repeatable or depends on the local herbivore community. Combining fine mapping with measurements of oviposition, consumption, larval performance, leaf area, regrowth, trichomes, alkaloids, and herbivory-induced gene expression would help resolve the sequence from genotype to herbivore behavior and performance, tissue loss, survival, and reproduction. These experiments could distinguish effects on herbivore establishment, resistance after arrival, and tolerance, while testing whether shared genomic signals reflect pleiotropy or tight linkage.

In summary, our findings support a view of herbivore resistance as a dynamic property of the plant–herbivore interaction, shaped by herbivore identity, developmental timing, and allelic combinations. Insect herbivore abundance can be uncoupled from tissue loss, and their associations with fitness can even differ in direction: greater late-season damage predicted lower reproductive success, whereas higher herbivore load did not indicate poorer plant performance. Resolving these components separately provides a basis for testing how genetic differences in defense influence survival and reproduction under heterogeneous herbivore pressure.

## Data availability

All the data, analysis code, and instructions for reproducing entirely the analyses and figures are publicly available in at https://github.com/icruz1989/datura-stramonium-qtl-2026.

## Author contributions

IMDC and JNF conceived the study, developed the methods, conducted the investigation, and secured funding. IMDC curated the data, performed the formal analyses, and wrote the first draft. JNF administered the project. Both authors reviewed and edited the manuscript.

## Acknowledgments

We thank the Fuentes family from San Francisco Mazapa, Teotihuacán, for allowing us to conduct the experiments on their land. We are grateful to Laura Cruz Rodríguez, Eduardo Delgadillo and P. L. Valverde Padilla for their help in the field. Rafael Torres and Adriana Pérez helped with the quantification of seed production. Thanks to Rosalinda Tapia López for logistical support. We are most grateful to SECIHTI for the financial support to perform genomic research in *Datura*, through the grant “Fronteras de la Ciencia” SECIHTI Mexico (# 2016-2/1527), and we acknowledge PAPIIT-DGAPA grant AG200717 to JNF. ChatGPT (access between January and December 2026) was used to polish grammar, text, and for coding writing assistance, debugging and improving of figures (data visualization). AI-generative text was only used in parts of the abstract and was edited and supervised by the authors.

## Ethics approval and consent to participate

All authors approved the manuscript.

