## Supplementary material for "Herbivore load and leaf damage in *Datura stramonium* have distinct genomic associations and contrasting links to reproduction"

*I. M. De-la-Cruz, imd5354@psu.edu, J. Núñez-Farfán, farfan@unam.mx

**Supplementary Figure S1.** Phenotypic distributions in the $F_2$ mapping population. Each of the 48 traits was standardized to a mean of zero (dashed line) and an SD of one. Densities use all available observations (*n*) and are scaled to their own maxima. The plotted range is −4.2 to 4.2 SD. Colors distinguish growth, chemistry, herbivore abundance, damage and resistance, and fitness. S1–S5 correspond to 15, 30, 45, 60, and 75 days after transplanting. We counted herbivores at S1–S3 and measured height at S1–S4. We counted *Trichobaris soror* larvae in fruits during seed counts. AUC denotes area under the curve. Table S1 gives the original scales and transformations. Relative fitness (*w*) was standardized without log transformation.

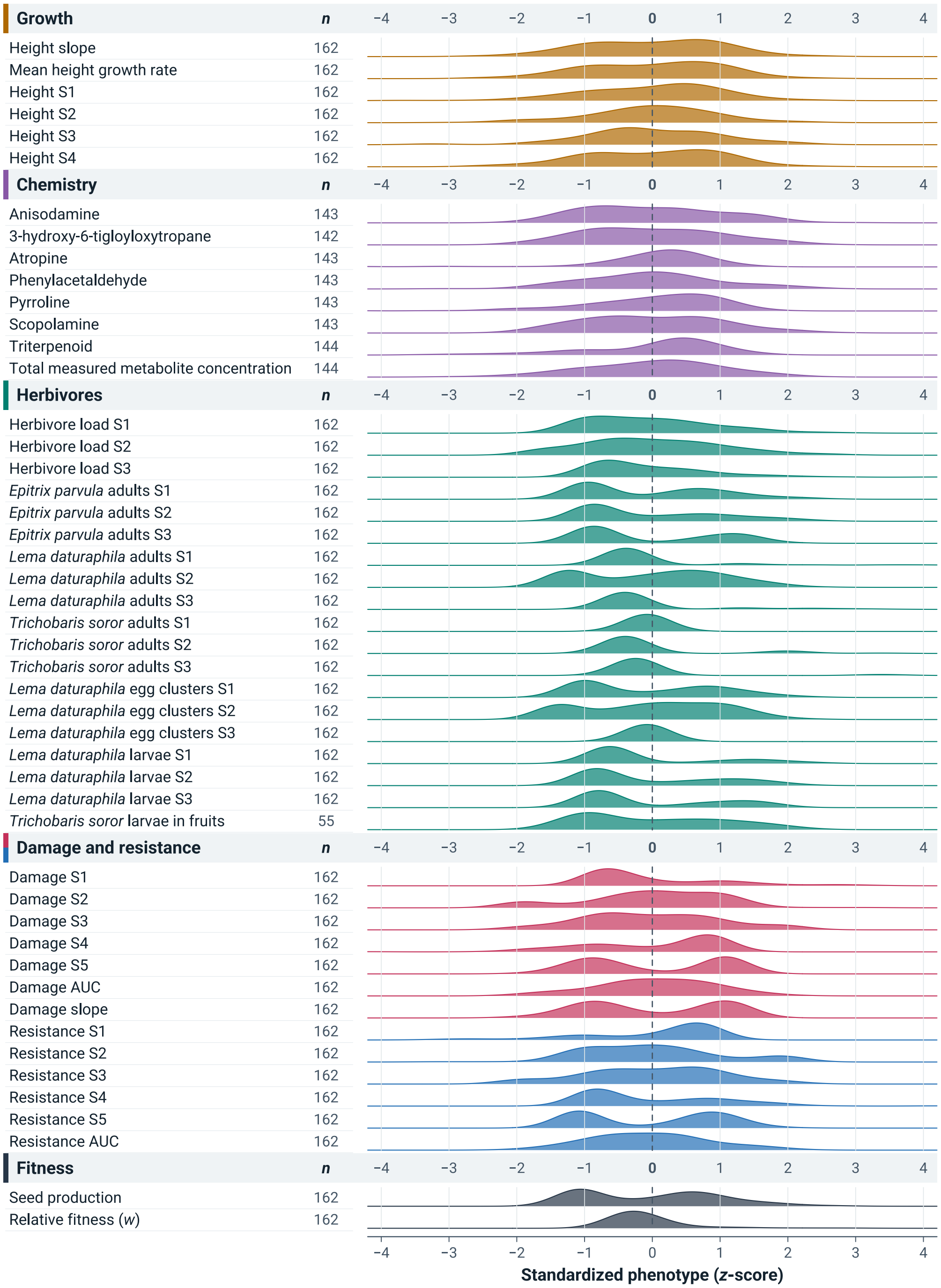

**Supplementary Table S1**. Descriptive statistics on the original scales for the $F_2$ mapping population. Sample sizes (n) count plants with a recorded value. SD denotes standard deviation.

| Trait | Trait class | Scale / unit | Analysis transformation | n | Mean | Median | SD | Range |
|---|---|---|---|---|---|---|---|---|
| Height slope | Growth | cm per census interval | Untransformed | 162 | 10.49 | 10.90 | 4.62 | -1.42 to 22.27 |
| Mean height growth rate | Growth | cm $day^{-1}$ | Untransformed | 162 | 0.99 | 1.03 | 0.47 | -0.21 to 2.20 |
| Height S1 | Growth | cm | Untransformed | 162 | 11.02 | 11.95 | 2.98 | 0.00 to 18.00 |
| Height S2 | Growth | cm | Untransformed | 162 | 15.75 | 16.00 | 4.60 | 2.00 to 37.00 |
| Height S3 | Growth | cm | Untransformed | 162 | 26.84 | 26.00 | 8.27 | 0.00 to 45.50 |
| Height S4 | Growth | cm | Untransformed | 162 | 51.69 | 54.00 | 20.94 | 0.00 to 106.00 |
| Anisodamine | Chemistry | original chemistry measurement scale | ln(1 + x) | 143 | 7.13e+06 | 4.25e+06 | 8.27e+06 | 6.28e+05 to 6.87e+07 |
| 3-hydroxy-6-tigloyloxytropane | Chemistry | original chemistry measurement scale | ln(1 + x) | 142 | 3.72e+06 | 1.60e+06 | 5.33e+06 | 1.47e+05 to 3.62e+07 |
| Atropine | Chemistry | original chemistry measurement scale | ln(1 + x) | 143 | 8.64e+07 | 6.82e+07 | 8.28e+07 | 16826.65 to 5.69e+08 |
| Phenylacetaldehyde | Chemistry | original chemistry measurement scale | ln(1 + x) | 143 | 1.82e+07 | 9.45e+06 | 2.51e+07 | 3.12e+05 to 1.47e+08 |
| Pyrroline | Chemistry | original chemistry measurement scale | ln(1 + x) | 143 | 3.32e+07 | 2.65e+07 | 2.73e+07 | 1.09e+05 to 1.49e+08 |
| Scopolamine | Chemistry | original chemistry measurement scale | ln(1 + x) | 143 | 2.65e+07 | 1.54e+07 | 2.89e+07 | 2.38e+06 to 1.99e+08 |
| Triterpenoid | Chemistry | original chemistry measurement scale | ln(1 + x) | 144 | 8.90e+07 | 6.86e+07 | 9.78e+07 | 1.85e+05 to 5.76e+08 |
| Total measured metabolite concentration | Chemistry | original chemistry measurement scale | ln(1 + x) | 144 | 2.63e+08 | 1.96e+08 | 2.37e+08 | 1.25e+07 to 1.37e+09 |
| Total herbivore load S1 | Herbivores | composite standardized index | Mean of component-specific z[ln(1 + count)] values | 162 | -0.00 | -0.07 | 0.57 | -0.61 to 3.16 |
| Total herbivore load S2 | Herbivores | composite standardized index | Mean of component-specific z[ln(1 + count)] values | 162 | 0.00 | -0.03 | 0.58 | -0.94 to 1.57 |
| Total herbivore load S3 | Herbivores | composite standardized index | Mean of component-specific z[ln(1 + count)] values | 162 | 0.00 | -0.17 | 0.64 | -0.48 to 4.06 |
| Adult *Epitrix parvula* S1 | Herbivores | count | ln(1 + count) | 162 | 1.84 | 1.00 | 2.50 | 0.00 to 13.00 |
| Adult *Epitrix parvula* S2 | Herbivores | count | ln(1 + count) | 162 | 1.97 | 0.00 | 2.93 | 0.00 to 14.00 |
| Adult *Epitrix parvula* S3 | Herbivores | count | ln(1 + count) | 162 | 3.69 | 0.00 | 4.80 | 0.00 to 20.00 |
| Adult *Lema daturaphila* S1 | Herbivores | count | ln(1 + count) | 162 | 0.33 | 0.00 | 0.98 | 0.00 to 6.00 |
| Adult *Lema daturaphila* S2 | Herbivores | count | ln(1 + count) | 162 | 2.50 | 2.00 | 2.74 | 0.00 to 16.00 |
| Adult *Lema daturaphila* S3 | Herbivores | count | ln(1 + count) | 162 | 0.33 | 0.00 | 1.00 | 0.00 to 9.00 |
| Adult *Trichobaris soror* S1 | Herbivores | count | ln(1 + count) | 162 | 0.01 | 0.00 | 0.08 | 0.00 to 1.00 |
| Adult *Trichobaris soror* S2 | Herbivores | count | ln(1 + count) | 162 | 0.19 | 0.00 | 0.51 | 0.00 to 4.00 |
| Adult *Trichobaris soror* S3 | Herbivores | count | ln(1 + count) | 162 | 0.07 | 0.00 | 0.33 | 0.00 to 3.00 |
| Egg clusters of *Lema daturaphila* S1 | Herbivores | count | ln(1 + count) | 162 | 2.51 | 1.00 | 3.26 | 0.00 to 17.00 |
| Egg clusters of *Lema daturaphila* S2 | Herbivores | count | ln(1 + count) | 162 | 3.64 | 2.50 | 3.88 | 0.00 to 24.00 |
| Egg clusters of *Lema daturaphila* S3 | Herbivores | count | ln(1 + count) | 162 | 0.19 | 0.00 | 2.36 | 0.00 to 30.00 |
| Larvae of *Lema daturaphila* S1 | Herbivores | count | ln(1 + count) | 162 | 6.78 | 0.00 | 14.14 | 0.00 to 75.00 |
| Larvae of *Lema daturaphila* S2 | Herbivores | count | ln(1 + count) | 162 | 12.52 | 0.00 | 22.32 | 0.00 to 127.00 |
| Larvae of *Lema daturaphila* S3 | Herbivores | count | ln(1 + count) | 162 | 11.71 | 0.00 | 18.38 | 0.00 to 60.00 |
| Larvae of *Trichobaris soror* in fruits | Herbivores | count | ln(1 + count) | 55 | 4.24 | 2.00 | 5.97 | 0.00 to 23.00 |
| Damage S1 | Damage / resistance | % leaf area damaged | Adjusted logit: p=(x+0.5)/101 | 162 | 3.95 | 0.20 | 9.99 | 0.00 to 58.00 |
| Damage S2 | Damage / resistance | % leaf area damaged | Adjusted logit: p=(x+0.5)/101 | 162 | 19.47 | 14.10 | 18.83 | 0.00 to 97.00 |
| Damage S3 | Damage / resistance | % leaf area damaged | Adjusted logit: p=(x+0.5)/101 | 162 | 49.29 | 44.50 | 36.97 | 0.00 to 100.00 |
| Damage S4 | Damage / resistance | % leaf area damaged | Adjusted logit: p=(x+0.5)/101 | 162 | 89.66 | 99.50 | 18.25 | 0.00 to 100.00 |
| Damage S5 | Damage / resistance | % leaf area damaged | Adjusted logit: p=(x+0.5)/101 | 162 | 56.73 | 41.00 | 41.51 | 0.00 to 100.00 |
| Damage AUC | Damage / resistance | percentage-point census intervals (0–400) | AUC/400, then adjusted logit | 162 | 188.76 | 192.50 | 62.04 | 0.00 to 327.15 |
| Damage slope | Damage / resistance | percentage points per census interval | Untransformed for summary; standardized version also used | 162 | 17.58 | 15.45 | 9.75 | -2.90 to 30.00 |
| Resistance S1 | Damage / resistance | % realized resistance | Adjusted logit: p=(x+0.5)/101 | 162 | 96.05 | 99.80 | 9.99 | 42.00 to 100.00 |
| Resistance S2 | Damage / resistance | % realized resistance | Adjusted logit: p=(x+0.5)/101 | 162 | 80.53 | 85.90 | 18.83 | 3.00 to 100.00 |
| Resistance S3 | Damage / resistance | % realized resistance | Adjusted logit: p=(x+0.5)/101 | 162 | 50.71 | 55.50 | 36.97 | 0.00 to 100.00 |
| Resistance S4 | Damage / resistance | % realized resistance | Adjusted logit: p=(x+0.5)/101 | 162 | 10.34 | 0.50 | 18.25 | 0.00 to 100.00 |
| Resistance S5 | Damage / resistance | % realized resistance | Adjusted logit: p=(x+0.5)/101 | 162 | 43.27 | 59.00 | 41.51 | 0.00 to 100.00 |
| Resistance AUC | Damage / resistance | percentage-point census intervals (0–400) | AUC/400, then adjusted logit | 162 | 211.24 | 207.50 | 62.04 | 72.85 to 400.00 |
| Number of seeds | Fitness | count | ln(1 + N) | 162 | 17.69 | 6.00 | 43.09 | 0.00 to 357.00 |
| Relative fitness | Fitness | relative fitness (w) | Raw w retained; ln(1 + w) also analyzed | 162 | 1.07 | 0.36 | 2.61 | 0.00 to 21.64 |

**Supplementary Figure S2.** Genomic positions and maximum LOD scores for plant and herbivore traits. Each row gives one of the 49 maxima, its chromosome, region, and map position in centimorgans (cM). Triangles mark herbivore traits and circles mark plant traits. Color distinguishes trait classes and size indicates the maximum LOD score. Region shading follows Figure 1. Asterisks denote significant (***, $\alpha = 0.05$), suggestive (**, $\alpha = 0.20$ only), or subthreshold (*) maxima based on trait-specific permutations. Complementary damage and resistance measures have identical maxima and appear in separate rows. No trait peaked on chromosome 9.

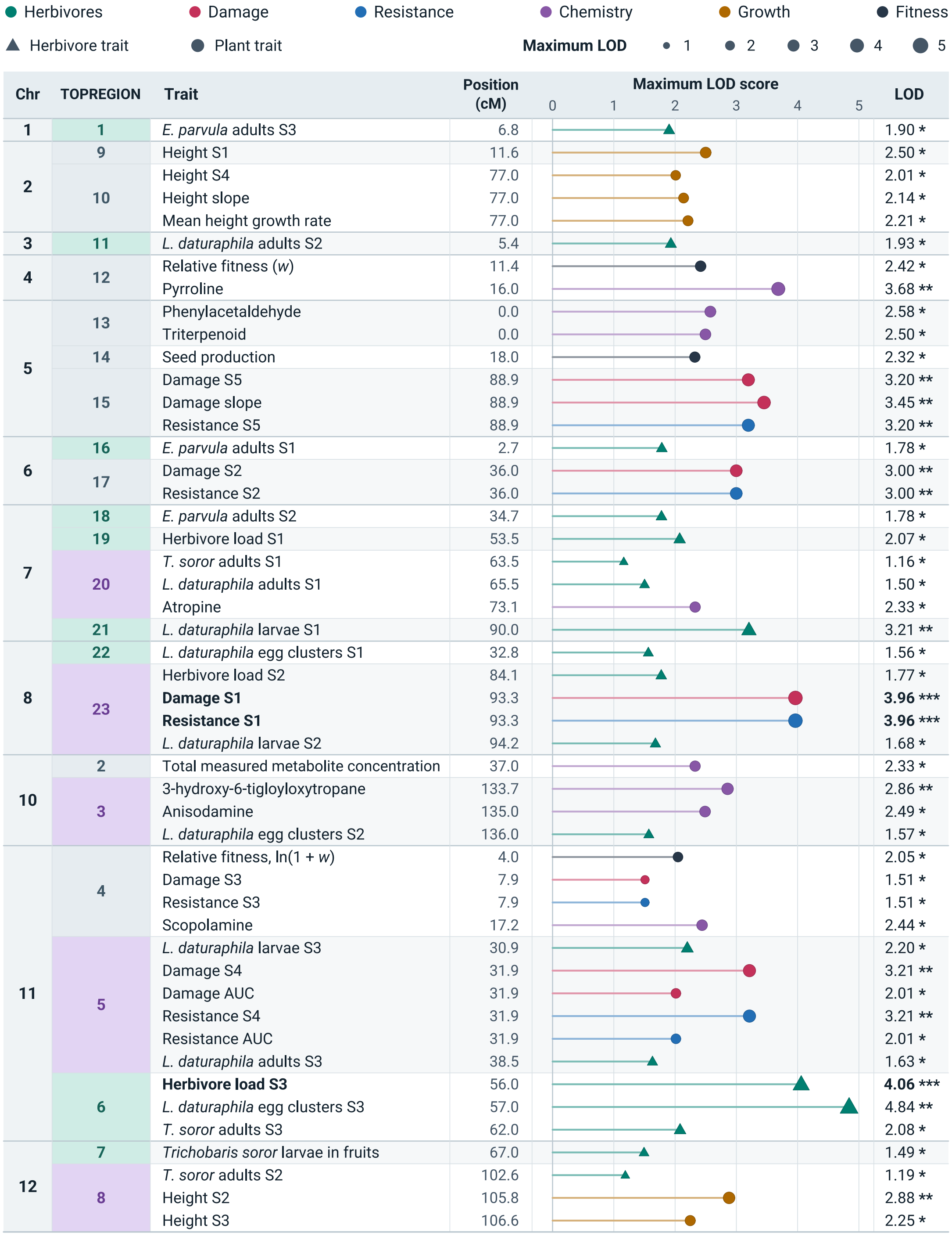


| Chr | TOPREGION | Trait | Position (cM) | LOD |
| --- | --- | --- | --- | --- |
| **1** | **1** | *E. parvula* adults S3 | 6.8 | 1.90 * |
| **2** | **9** | Height S1 | 11.6 | 2.50 * |
| | **10** | Height S4 | 77.0 | 2.01 * |
| | | Height slope | 77.0 | 2.14 * |
| | | Mean height growth rate | 77.0 | 2.21 * |
| **3** | **11** | *L. daturaphila* adults S2 | 5.4 | 1.93 * |
| **4** | **12** | Relative fitness ($w$) | 11.4 | 2.42 * |
| | | Pyrroline | 16.0 | 3.68 ** |
| **5** | **13** | Phenylacetaldehyde | 0.0 | 2.58 * |
| | | Triterpenoid | 0.0 | 2.50 * |
| | **14** | Seed production | 18.0 | 2.32 * |
| | **15** | Damage S5 | 88.9 | 3.20 ** |
| | | Damage slope | 88.9 | 3.45 ** |
| | | Resistance S5 | 88.9 | 3.20 ** |
| **6** | **16** | *E. parvula* adults S1 | 2.7 | 1.78 * |
| | **17** | Damage S2 | 36.0 | 3.00 ** |
| | | Resistance S2 | 36.0 | 3.00 ** |
| **7** | **18** | *E. parvula* adults S2 | 34.7 | 1.78 * |
| | **19** | Herbivore load S1 | 53.5 | 2.07 * |
| | **20** | *T. soror* adults S1 | 63.5 | 1.16 * |
| | | *L. daturaphila* adults S1 | 65.5 | 1.50 * |
| | | Atropine | 73.1 | 2.33 * |
| | **21** | *L. daturaphila* larvae S1 | 90.0 | 3.21 ** |
| **8** | **22** | *L. daturaphila* egg clusters S1 | 32.8 | 1.56 * |
| | **23** | Herbivore load S2 | 84.1 | 1.77 * |
| | | **Damage S1** | 93.3 | **3.96** *** |
| | | **Resistance S1** | 93.3 | **3.96** *** |
| | | *L. daturaphila* larvae S2 | 94.2 | 1.68 * |
| **10** | **2** | Total measured metabolite concentration | 37.0 | 2.33 * |
| | **3** | 3-hydroxy-6-tigloyloxytropane | 133.7 | 2.86 ** |
| | | Anisodamine | 135.0 | 2.49 * |
| | | *L. daturaphila* egg clusters S2 | 136.0 | 1.57 * |
| **11** | **4** | Relative fitness, $\ln(1 + w)$ | 4.0 | 2.05 * |
| | | Damage S3 | 7.9 | 1.51 * |
| | | Resistance S3 | 7.9 | 1.51 * |
| | | Scopolamine | 17.2 | 2.44 * |
| | **5** | *L. daturaphila* larvae S3 | 30.9 | 2.20 * |
| | | Damage S4 | 31.9 | 3.21 ** |
| | | Damage AUC | 31.9 | 2.01 * |
| | | Resistance S4 | 31.9 | 3.21 ** |
| | | Resistance AUC | 31.9 | 2.01 * |
| | | *L. daturaphila* adults S3 | 38.5 | 1.63 * |
| | **6** | **Herbivore load S3** | 56.0 | **4.06** *** |
| | | *L. daturaphila* egg clusters S3 | 57.0 | 4.84 ** |
| | | *T. soror* adults S3 | 62.0 | 2.08 * |
| **12** | **7** | *Trichobaris soror* larvae in fruits | 67.0 | 1.49 * |
| | **8** | *T. soror* adults S2 | 102.6 | 1.19 * |
| | | Height S2 | 105.8 | 2.88 ** |
| | | Height S3 | 106.6 | 2.25 * |

**Supplementary Figure S3.** Counts of trait maxima by genomic region and census. **(A)** Five insect counts and composite load at S1–S3 yielded 18 maxima in 13 regions. **(B)** Foliar damage at S1–S5 and the area under the damage curve (AUC, right of the dashed line) yielded six maxima in five regions. Cell values count maxima per region. Darker blue indicates more maxima and gray indicates none. A dagger (†) marks cells with at least one significant or suggestive maximum (Figure 1B). Damage met this criterion at S1, S2, S4, and S5. S1–S5 correspond to 15, 30, 45, 60, and 75 days after transplanting.

**A**

Number of maxima: 0 | 1 | 2 | 3

| TOPREGION | Chr | S1<br>Day 15 | S2<br>Day 30 | S3<br>Day 45 |
|---|---|---|---|---|
| **16** | 6 | 1 | | |
| **19** | 7 | 1 | | |
| **20** | 7 | 2 | | |
| **21** | 7 | 1† | | |
| **22** | 8 | 1 | | |
| **11** | 3 | | 1 | |
| **18** | 7 | | 1 | |
| **23** | 8 | | 2 | |
| **3** | 10 | | 1 | |
| **8** | 12 | | 1 | |
| **1** | 1 | | | 1 |
| **5** | 11 | | | 2 |
| **6** | 11 | | | 3† |

**B**

| TOPREGION | Chr | S1<br>Day 15 | S2<br>Day 30 | S3<br>Day 45 | S4<br>Day 60 | S5<br>Day 75 | AUC |
|---|---|---|---|---|---|---|---|
| **23** | 8 | 1† | | | | | |
| **17** | 6 | | 1† | | | | |
| **4** | 11 | | | 1 | | | |
| **5** | 11 | | | | 1† | | 1 |
| **15** | 5 | | | | | 1† | |

**Supplementary Figure S4.** Herbivore traits represented in each of 14 genomic regions. The 19 links connect regions to seven categories defined by insect species and life stage or by the composite load index. Line color identifies the species or composite load. Repeated maxima across censuses contribute one link per category and region. EP denotes *Epitrix parvula*, LD denotes *Lema daturaphila*, and TS denotes *Trichobaris soror*. For *T. soror*, adults on leaves and larvae in fruits form separate categories. Links include maxima below the permutation thresholds.

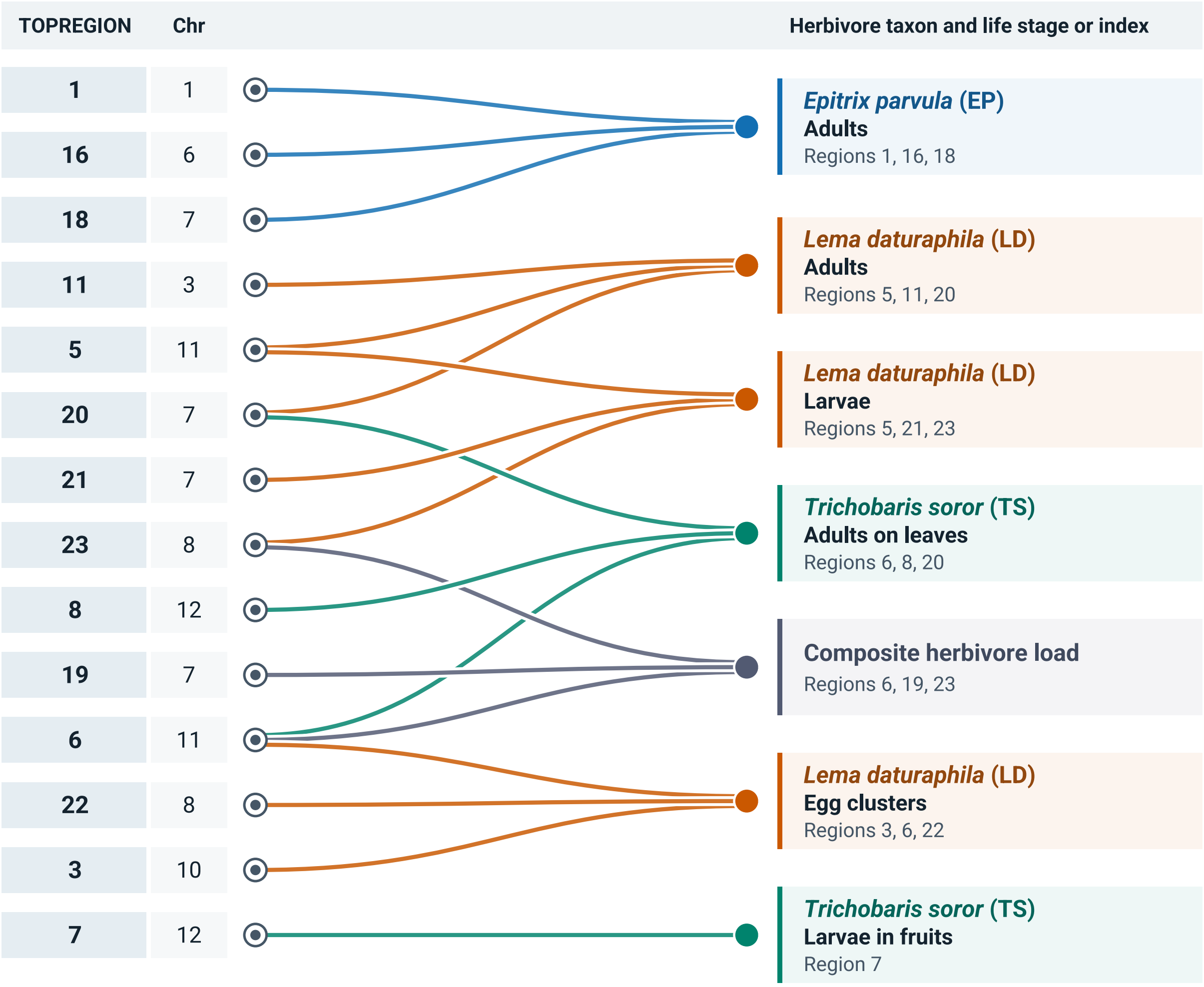

**Supplementary Figure S5.** Genotype profiles for TOPREGIONs 1–12. Points show standardized trait means ± SE for Teotihuacán homozygotes (AA), heterozygotes (AB), and Ticumán homozygotes (BB). Numbers below genotypes give sample sizes. The dashed line marks the overall trait mean. At TOPREGION 7, the single BB observation has no SE. AUC denotes area under the curve. Genotypes sharing a letter did not differ significantly in Tukey-adjusted comparisons ($\alpha = 0.05$). **Δz** is the standardized difference between homozygote means (BB − AA). For relative fitness, we standardized $\ln(1 + w)$ at TOPREGION 4 and $w$ at TOPREGION 12. Only the latter contributed to the inheritance and directional summaries.

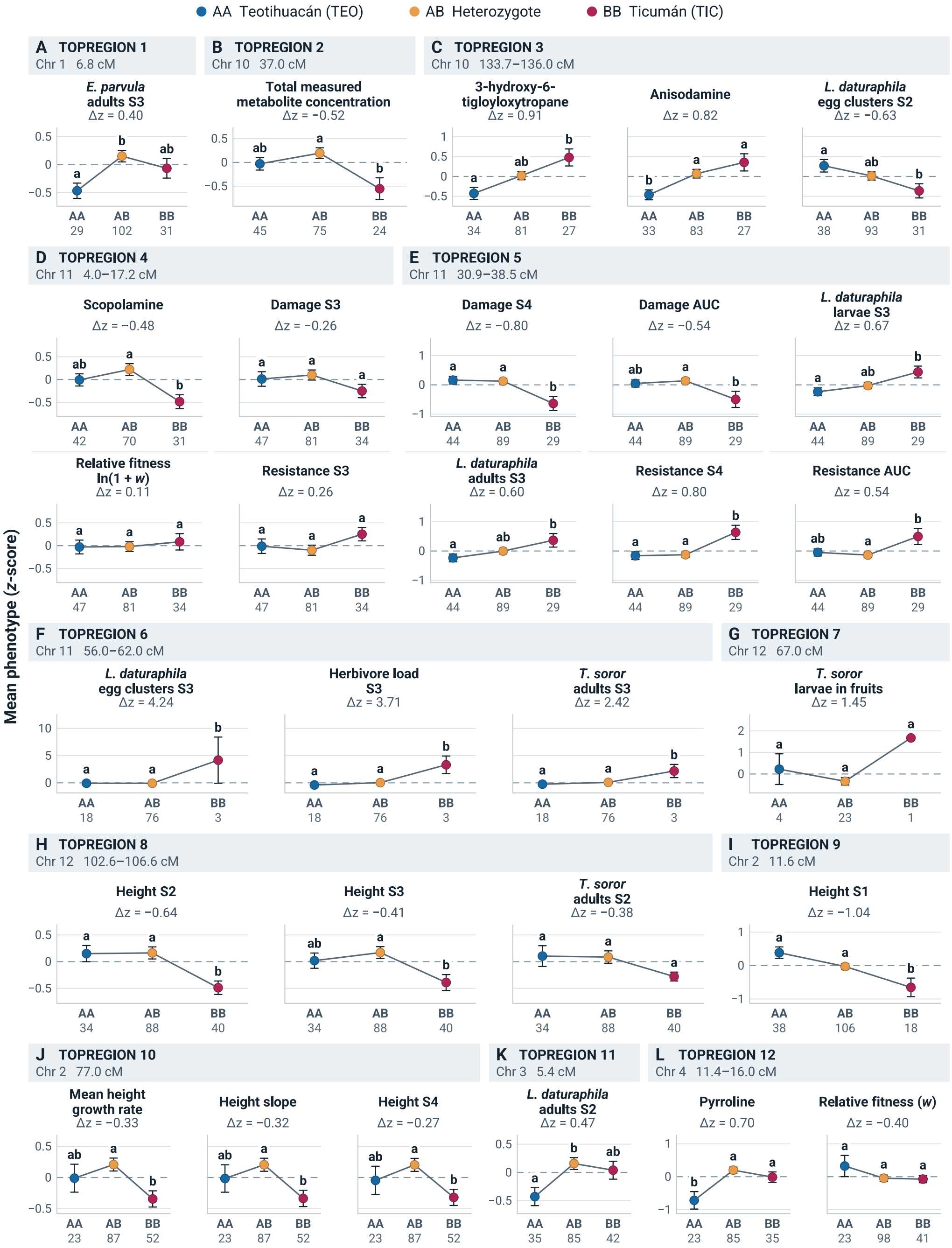

**Supplementary Figure S6.** Genotype profiles for TOPREGIONs 13–23. Points show standardized trait means ± SE for Teotihuacán homozygotes (AA), heterozygotes (AB), and Ticumán homozygotes (BB). Numbers below genotypes give sample sizes. The dashed line marks the overall trait mean. Genotypes sharing a letter did not differ significantly in Tukey-adjusted comparisons ($\alpha = 0.05$). $\Delta z$ is the standardized difference between homozygote means (BB − AA). No BB plants were assigned at TOPREGION 17, so $\Delta z$ could not be estimated.

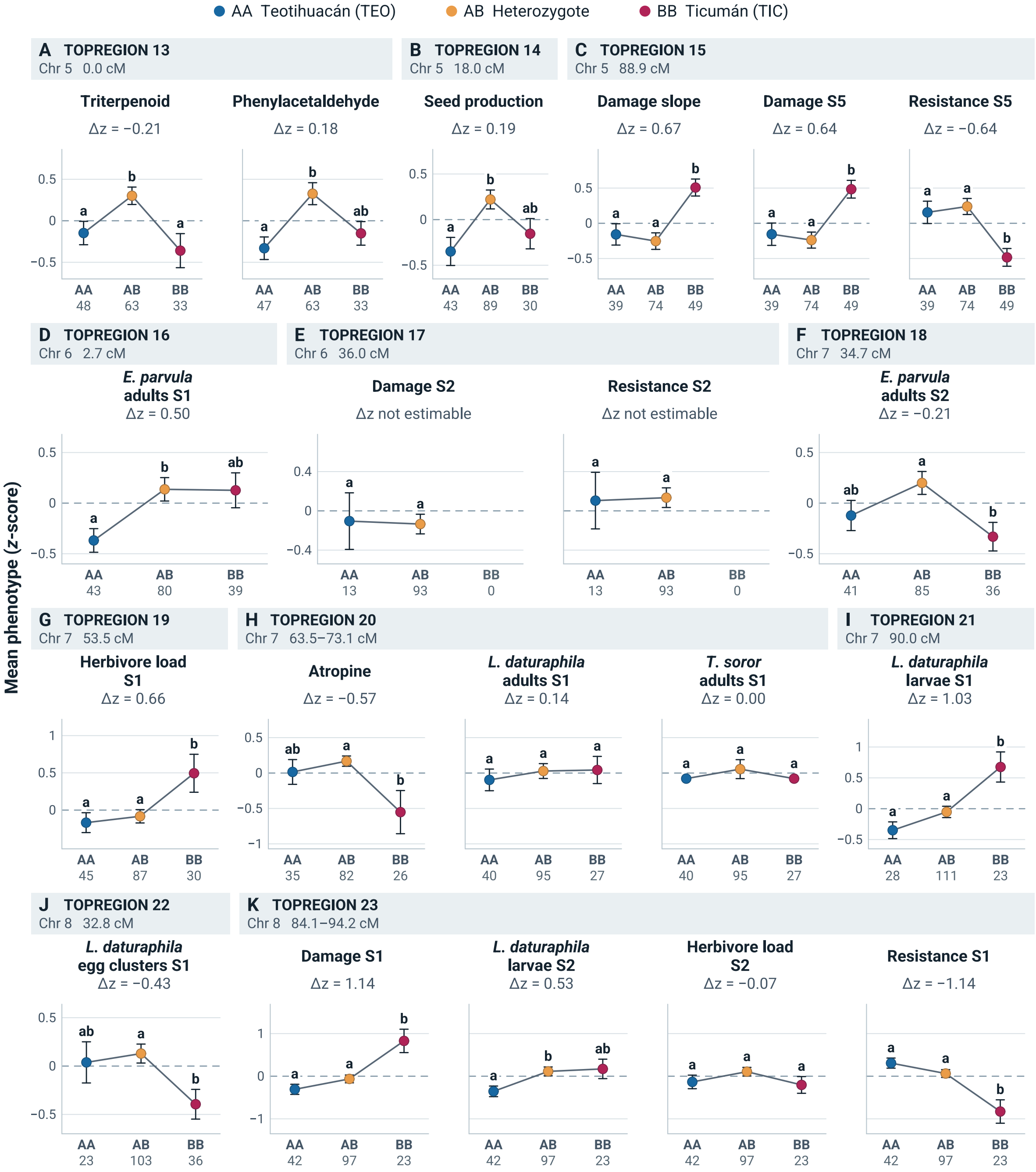

**Supplementary Figure S7.** Direction of parental contrasts across traits and regions. Cell colors and signed values show the median difference between Ticumán and Teotihuacán homozygotes (BB − AA, in SD units) after orienting each contrast toward the predicted Ticumán phenotype. Positive values (green) indicate higher metabolite concentrations, resistance, or fitness, or lower herbivore counts, load, or damage. Negative values (magenta) indicate the opposite. Circle size and the number inside each circle indicate how many contrasts were estimable. An × marks the absence of BB plants. Light gray indicates no profile. The 35 estimable contrasts exclude growth and include relative fitness only at TOPREGION 12. Resistance is shown for comparison and was not counted separately from damage.

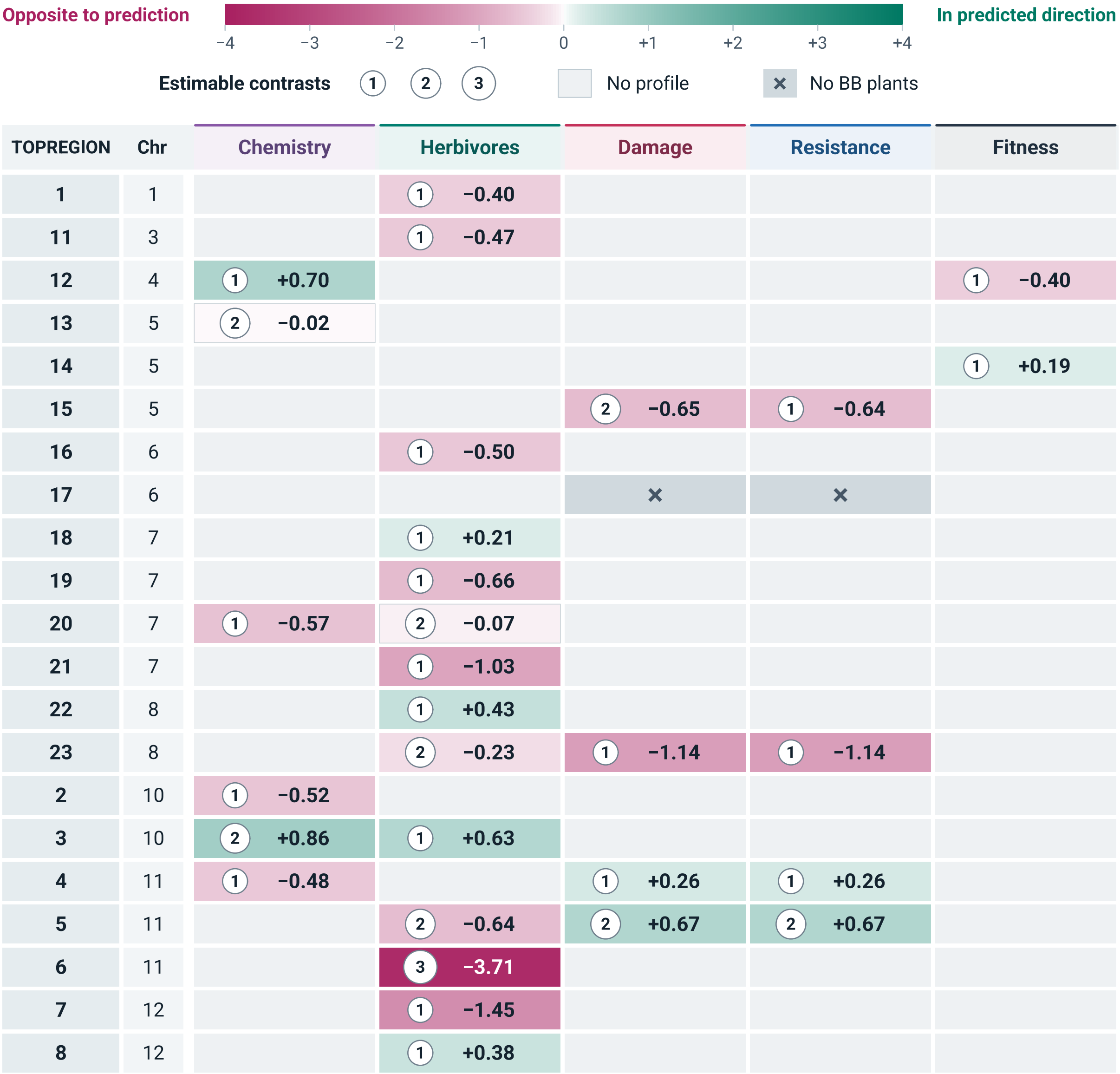



| TOPREGION | Chr | Chemistry | Herbivores | Damage | Resistance | Fitness |
|---|---|---|---|---|---|---|
| **1** | 1 | | ① **−0.40** | | | |
| **11** | 3 | | ① **−0.47** | | | |
| **12** | 4 | ① **+0.70** | | | | ① **−0.40** |
| **13** | 5 | ② **−0.02** | | | | |
| **14** | 5 | | | | | ① **+0.19** |
| **15** | 5 | | | ② **−0.65** | ① **−0.64** | |
| **16** | 6 | | ① **−0.50** | | | |
| **17** | 6 | | | × | × | |
| **18** | 7 | | ① **+0.21** | | | |
| **19** | 7 | | ① **−0.66** | | | |
| **20** | 7 | ① **−0.57** | ② **−0.07** | | | |
| **21** | 7 | | ① **−1.03** | | | |
| **22** | 8 | | ① **+0.43** | | | |
| **23** | 8 | | ② **−0.23** | ① **−1.14** | ① **−1.14** | |
| **2** | 10 | ① **−0.52** | | | | |
| **3** | 10 | ② **+0.86** | ① **+0.63** | | | |
| **4** | 11 | ① **−0.48** | | ① **+0.26** | ① **+0.26** | |
| **5** | 11 | | ② **−0.64** | ② **+0.67** | ② **+0.67** | |
| **6** | 11 | | ③ **−3.71** | | | |
| **7** | 12 | | ① **−1.45** | | | |
| **8** | 12 | | ① **+0.38** | | | |
